# BRAF^V600E^-driven ERK activation induces reversible sarcomere disruption and H3K27ac redistribution in neonatal cardiomyocytes

**DOI:** 10.64898/2026.12.18.773123

**Authors:** Kyoko Ueda, Hijiri Inoue, Ruiwen Yang, Chisato Okamoto, Hidetaka Kioka, Osamu Tsukamoto, Ken Matsuoka, Seiji Takashima, Hisakazu Kato

## Abstract

Adult cardiomyocytes sustain lifelong contraction despite limited proliferative capacity. Growth signals in these cells generally induce hypertrophy rather than cell division, raising the question of how sustained oncogenic MAPK signaling affects their contractile apparatus and its regulatory state. We expressed BRAF^V600E^ in neonatal rat cardiomyocytes to examine this response. BRAF^V600E^ profoundly disrupted sarcomere organization and induced an elongated cellular morphology. Transcriptome-wide analysis revealed decreased expression of sarcomere-associated genes, consistent with the observed structural changes. MEK inhibition initiated after the phenotype emerged promoted sarcomere reorganization and attenuated the downregulation of sarcomere-associated genes. H3K27ac profiling by CUT&Tag revealed selective gains and losses at regulatory regions. Regions losing H3K27ac were enriched for MEF2 motifs and overlapped published mouse cardiomyocyte MEF2 binding sites associated with cardiac genes, whereas regions gaining H3K27ac were enriched for AP-1 motifs. Together, these findings link oncogenic MAPK signaling to a reversible disruption of cardiomyocyte sarcomere organization, accompanied by changes in gene expression and regulatory chromatin.

## INTRODUCTION

Cardiomyocytes sustain contraction throughout life while maintaining an ordered sarcomere network and a specialized gene expression program. Most adult mammalian cardiomyocytes have limited proliferative capacity, although cell renewal is not entirely absent (1). Growth-promoting signals therefore commonly elicit hypertrophy rather than cell division. Epidermal growth factor, for example, induces hypertrophic responses in cultured neonatal rat ventricular cardiomyocytes (2). Neonatal cardiomyocytes retain greater cell-cycle plasticity than adult cells (3, 4) and provide a model for examining how oncogenic signaling affects the contractile apparatus.

Oncogenic RAS–RAF–MEK–ERK signaling drives tumor growth, and BRAF^V600E^ is a well-characterized activating mutation (5). In cardiomyocytes, BRAF^V600E^ has been linked to hypertrophy in vivo (6), while sustained expression in engineered neonatal rat myocardium has been reported to impair sarcomere organization and contractile function and to alter cell-cycle activity (7). These studies establish that oncogenic BRAF signaling affects cardiomyocyte structure, but the chromatin changes associated with this response remain poorly characterized.

Here, we show that BRAF^V600E^ expression in neonatal rat cardiomyocytes disrupts sarcomere organization and suppresses the expression of sarcomere-associated genes. These changes were substantially reversed by delayed MEK inhibition. Chromatin profiling further revealed selective loss and gain of H3K27ac. Our findings link aberrant MAPK signaling to reversible changes in sarcomere organization and gene expression, accompanied by alterations in regulatory chromatin.

## RESULTS

### BRAF^V600E^ disrupts sarcomere organization and reduces contractile gene expression

To examine how oncogenic BRAF signaling affects the cardiomyocyte contractile apparatus, we transduced neonatal rat ventricular cardiomyocytes with lentiviruses encoding BRAF^V600E^ or the kinase-inactive BRAF S465D/S467D mutant (hereafter, SSDD) (8). Puromycin was added 24 h after transduction, and BRAF-expressing cells were selected for 48 h. Immunoblotting at 72 h after transduction confirmed expression of both proteins. BRAF^V600E^, but not BRAF^SSDD^, increased ERK1/2 phosphorylation at 72 h after transduction (Fig. 1A). The MEK1/2 inhibitor trametinib, added 24 h after transduction, suppressed ERK1/2 phosphorylation.

**Figure 1.**
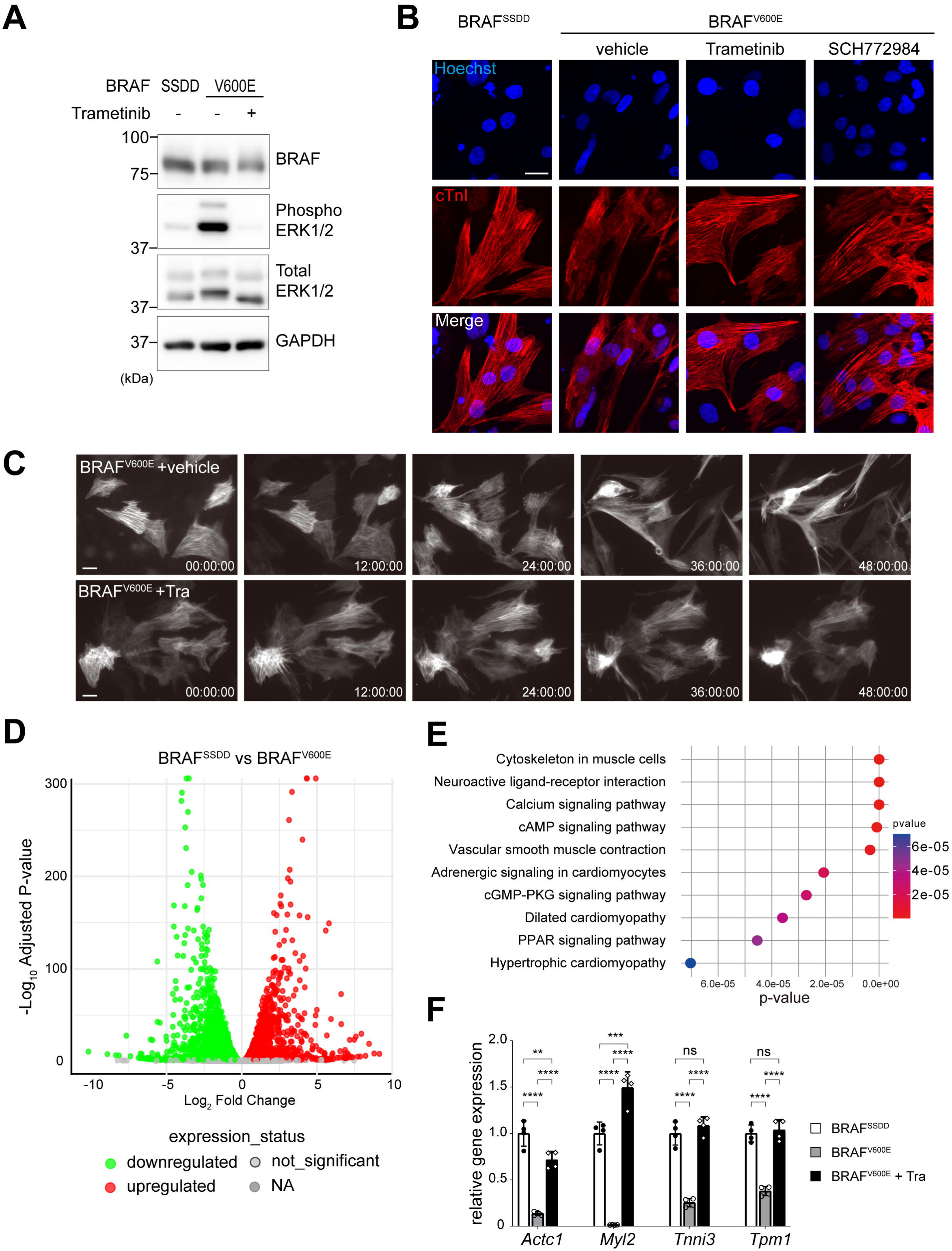
BRAF^V600E^ disrupts sarcomeres and suppresses contractile gene expression. (A) Immunoblot analysis of cardiomyocytes expressing BRAF^S465D/S467D (SSDD)^ or BRAF^V600E^ at 72 h after transduction, with DMSO or trametinib treatment as indicated. (B) Representative immunofluorescence images of cardiomyocytes expressing BRAF^SSDD^ or BRAF^V600E^, treated with vehicle, trametinib, or SCH772984 as indicated. Scale bar, 20 μm. (C) Representative time-lapse imaging of LifeAct-labeled actin in BRAF^V600E^-expressing cardiomyocytes with or without trametinib (Tra, 100 nM). Imaging and treatment began 24 h after transduction; displayed times indicate elapsed imaging time. Scale bar, 20 μm. (D) Volcano plot of differential gene expression in BRAF^V600E^-expressing cardiomyocytes relative to BRAF^SSDD^-expressing cells. RNA was collected 72 h after transduction (n = 2 biological replicates per group). (E) KEGG enrichment analysis of genes downregulated by BRAF^V600E^ expression. (F) Quantitative RT-PCR analysis of contractile gene expression in the indicated groups. Expression was normalized to *Rn18s* and expressed relative to the BRAF^SSDD^ group (n = 4 culture dishes per condition). For (A), (B), and (F), inhibitors or vehicle were added 24 h after transduction, and cells were harvested or fixed at 72 h after transduction. Quantitative data are presented as mean ± SD. Statistical significance in (F) was assessed using one-way ANOVA followed by Tukey’s multiple comparison test. \*\**P* < 0.01; \*\*\**P* < 0.001; \*\*\*\**P* < 0.0001; ns, not significant.

Cardiac troponin I staining revealed marked disruption of sarcomere organization and an elongated morphology in BRAF^V600E^-expressing cells compared with BRAF^SSDD^-expressing cells (Fig. 1B). Both trametinib and the ERK inhibitor SCH772984 attenuated these changes. To follow these changes in living cells, we expressed TagGFP-tagged LifeAct (9) using an adenoviral vector and performed time-lapse imaging of filamentous actin (Fig. 1C, Supplementary Movie S1). A striated actin pattern was visible at 24 h after BRAF^V600E^ transduction but became progressively less distinct from 48 to 72 h as the cells elongated and moved. Concurrent trametinib treatment preserved the striated pattern.

To determine whether the progressive loss of the striated actin pattern was accompanied by changes in gene expression, we next performed RNA sequencing of BRAF^V600E^–expressing cardiomyocytes. RNA-seq revealed widespread changes in gene expression (Fig. 1D). Among these changes, downregulated genes were enriched in KEGG pathways associated with cardiomyocyte structure and function (Fig. 1E). Consistent with these findings, quantitative PCR showed reduced expression of the sarcomere-associated genes *Actc1*, *Myl2*, *Tnni3*, and *Tpm1*. Concurrent trametinib treatment attenuated the reduction in their expression (Fig. 1F). Together, these findings show that aberrant ERK activation by BRAF^V600E^ disrupts sarcomere organization and reduces contractile gene expression, with both changes attenuated by concurrent MEK inhibition.

### Delayed MEK inhibition restores sarcomere features and gene expression

Having found that concurrent MEK inhibition attenuated both sarcomere disruption and the reduction in contractile gene expression, we next asked whether these changes could be reversed after they had emerged. We therefore added trametinib or DMSO to BRAF^V600E^–expressing cells 72 h after transduction, when sarcomere disorganization was already evident. In the DMSO condition, elongated cells with poorly organized sarcomeric patterns persisted. After trametinib addition, striated actin patterns consistent with sarcomeric organization gradually reappeared, particularly at 144 and 168 h after transduction, corresponding to 72 and 96 h after drug addition (Fig. 2A, Supplementary Movie S2). These images document structural reorganization.

**Figure 2.**
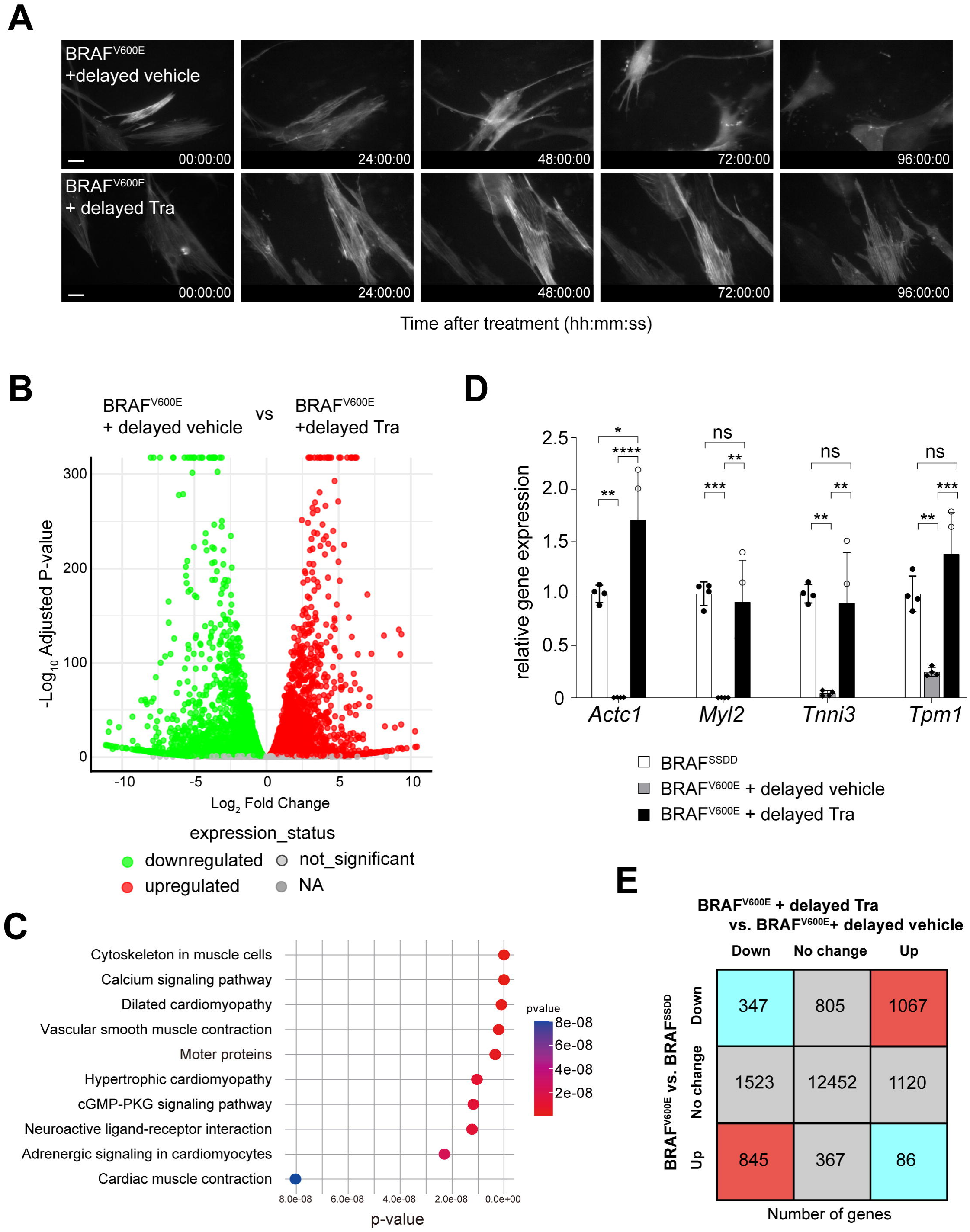
Delayed MEK inhibition restores sarcomeric patterns and contractile gene expression. (A) Representative time-lapse imaging of LifeAct-labeled actin following addition of trametinib (100 nM) or DMSO at 72 h after BRAF^V600E^ transduction. Displayed times indicate elapsed time after treatment initiation. Scale bar, 20 μm. (B) Volcano plot of differential gene expression in BRAF^V600E^-expressing cardiomyocytes treated with delayed trametinib relative to those treated with vehicle. RNA was collected 96 h after treatment initiation, corresponding to 168 h after transduction (n = 2 biological replicates per group). (C) KEGG pathway enrichment among genes upregulated after delayed trametinib treatment. (D) Quantitative RT-PCR analysis of contractile gene expression of cardiomyocytes expressing BRAF^SSDD^ or BRAF^V600E^, treated with or without delayed trametinib (Tra) as indicated, normalized to *Rn18s* and expressed relative to the BRAF^SSDD^ group. Cells were collected at the same time point as in (B) (n = 4 culture dishes per condition). (E) Cross-tabulation of gene-expression changes induced by BRAF^V600E^ and delayed trametinib treatment. Genes were classified as upregulated (log₂ fold change > 1.5), downregulated (log₂ fold change < −1.5), or unchanged (−1.5 ≤ log₂ fold change ≤ 1.5), without additional filtering by adjusted P value. The two comparisons were matched using common gene IDs. Only genes with nonmissing log₂ fold-change values in both comparisons were included (18,612 genes). Red and cyan indicate changes in opposite and concordant directions, respectively, between the two comparisons. Tra, trametinib. Quantitative data are presented as mean ± SD. Statistical significance in (D) was assessed using one-way ANOVA followed by Tukey’s post hoc test. \**P* < 0.05; \*\**P* < 0.01; \*\*\**P* < 0.001; \*\*\*\**P* < 0.0001; ns, not significant.

The structural reorganization following delayed trametinib treatment was accompanied by changes in gene expression, as revealed by RNA-seq (Fig. 2B). Among genes upregulated after treatment, KEGG analysis highlighted pathways associated with cardiomyocyte structure and function (Fig. 2C). Quantitative PCR showed that delayed trametinib treatment restored the expression of *Actc1*, *Myl2*, *Tnni3*, and *Tpm1* to near or above control levels (Fig. 2D). The KEGG pathways enriched among genes upregulated after delayed trametinib treatment largely overlapped with those enriched among genes downregulated by BRAF^V600E^ (Figs. 1E and 2C). To assess whether this response extended beyond the four sarcomere-associated genes, we compared the direction of expression changes in the two RNA-seq contrasts. Of the 2,219 genes downregulated by BRAF^V600E^, 1,067 (48%) were upregulated after delayed trametinib treatment; conversely, 845 of the 1,298 genes upregulated by BRAF^V600E^ (65%) were downregulated after treatment (Fig. 2E). Thus, delayed MEK inhibition opposed a substantial, but incomplete, portion of the BRAF^V600E^-associated transcriptional response. Together, these findings show that delayed MEK inhibition restores striated actin patterns and substantially reverses the BRAF^V600E^-induced suppression of the cardiomyocyte contractile gene program.

### Selective H3K27ac changes accompany the BRAF^V600E^-induced transcriptional response

The recovery of sarcomere-related gene expression after delayed MEK inhibition prompted us to examine H3K27ac, a histone modification associated with active regulatory regions, in BRAF^V600E^-expressing cardiomyocytes. Genome-wide H3K27ac signals were correlated between biological replicates within each group (Pearson’s r = 0.880 for BRAF^SSDD^ and 0.876 for BRAF^V600E^; Fig. S1). CUT&Tag profiling showed reduced H3K27ac signals at the *Actc1* and *Myl2* loci compared with BRAF^SSDD^-expressing cells (Fig. 3A).

**Figure 3.**
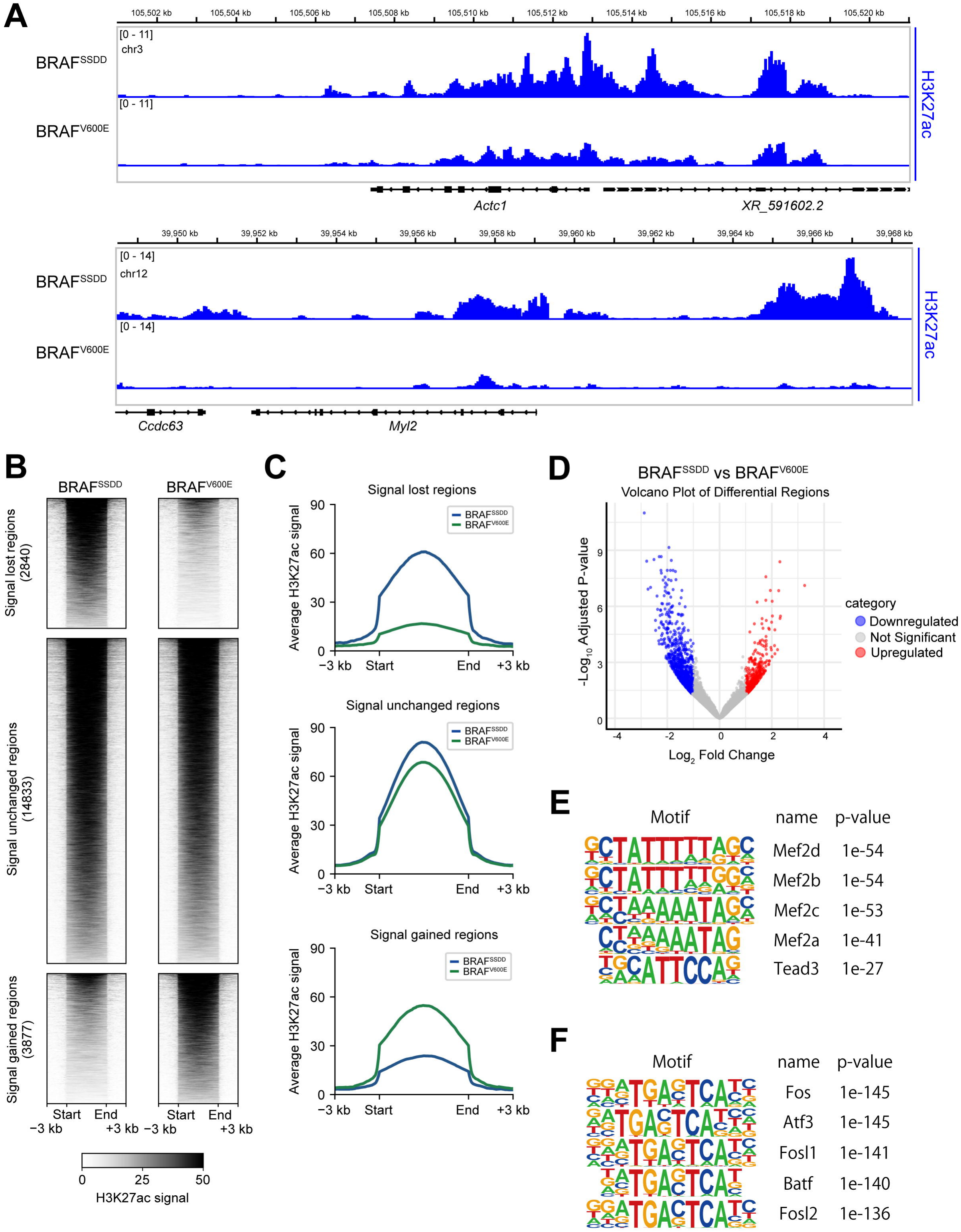
BRAF^V600E^ induces selective changes in regulatory chromatin. (A) H3K27ac CUT&Tag profiles at representative contractile gene loci in BRAF^SSDD^- and BRAF^V600E^-expressing cardiomyocytes. Tracks show the mean H3K27ac signal from two biological replicates per group. (B) Heat maps of H3K27ac signals in regions classified by the ratio of mean signals in BRAF^V600E^- versus BRAF^SSDD^-expressing cardiomyocytes as decreased (ratio ≤ 0.5; 2,840 regions), unchanged (0.5 < ratio < 1.5; 14,833 regions), or increased (ratio ≥ 1.5; 3,877 regions). Peak regions were scaled to 6 kb, with 3-kb flanking regions on either side. Start and End indicate the boundaries of the scaled peak regions. The grayscale in B and the profiles in C represent CPM-normalized H3K27ac signals. (C) Average H3K27ac signal profiles for the regions shown in B. (D) Volcano plot of differential H3K27ac signals assessed using DiffBind with DESeq2. Red and blue indicate regions with FDR < 0.05 and log2 fold change > 1 or < −1, respectively; all other regions are gray. (E, F) The top five enriched known motifs identified using HOMER in separately selected regions with decreased (E) or increased (F) H3K27ac signals. Regions were selected using a separate DESeq2 analysis with adjusted P < 0.05 and classified by the direction of change, without an additional fold-change cutoff. CUT&Tag was performed using two biological replicates per group.

We next examined whether changes in H3K27ac extended beyond these representative loci. Classification based on the ratio of mean H3K27ac signals in BRAF^V600E^- versus BRAF^SSDD^-expressing cardiomyocytes identified 2,840 regions with reduced signal, 3,877 with increased signal, and 14,833 classified as unchanged (Fig. 3B, C). Differential H3K27ac analysis using DiffBind/DESeq2 is shown in Fig. 3D. For motif enrichment analysis, regions with significantly decreased or increased H3K27ac signals were selected using a separate DESeq2 analysis. HOMER analysis revealed enrichment of MEF2 and AP-1 family motifs in the decreased and increased regions, respectively (Fig. 3E, F). Because *Mef2b* and *Mef2d* expression was low in the RNA-seq data, we focused the subsequent analysis on MEF2A and MEF2C as candidate factors associated with the regions showing H3K27ac loss.

To explore the functional associations of the signal-loss and signal-gain regions defined in Figs. 3B and C, we performed binding-site overlap, motif scanning, and Gene Ontology analyses (Fig. S2A). Genes assigned to H3K27ac-loss regions overlapping published mouse cardiomyocyte MEF2A or MEF2C ChIP-seq peaks (10) were enriched for cardiac contraction and muscle development terms (Fig. S2B, C). Genes assigned to predicted AP-1 motif occurrences within H3K27ac-gain regions were enriched for mesenchymal development and transforming growth factor beta response terms (Fig. S2D).

Together, these analyses link BRAF^V600E^-associated H3K27ac loss to candidate MEF2-associated regions near genes involved in cardiac contraction and muscle development, and H3K27ac gain to AP-1 motif-containing regions associated with mesenchymal development.

## DISCUSSION

In this study, we showed that BRAF^V600E^ expression in neonatal cardiomyocytes disrupts sarcomeric organization and suppresses a broad contractile gene program. Delayed MEK inhibition was followed by reappearance of striated actin patterns and substantial recovery of contractile gene expression. H3K27ac profiling revealed selective loss at regions enriched for MEF2 motifs and gain at regions enriched for AP-1 motifs.

Growth-promoting signals in cardiomyocytes commonly induce hypertrophy, but their effects on the maintenance of the specialized contractile phenotype also require consideration. Our findings suggest that persistent oncogenic activation of a growth-associated signaling pathway can compromise the gene program and sarcomeric organization supporting contraction. Strash et al. reported sarcomere disruption and functional impairment following BRAF^V600E^ expression in engineered cardiac tissues, with recovery depending on the duration of BRAF activation (7). Although short-lived activation permitted recovery, most established phenotypic changes were not reversed by ERK inhibition. In our study, delayed MEK inhibition in two-dimensional cultures of neonatal rat cardiomyocytes promoted sarcomere reorganization and recovery of contractile gene expression without switching off BRAF^V600E^ expression. These findings indicate that the reversibility of BRAF-induced changes depends on the experimental conditions, although the contributions of culture organization, treatment timing, and the level of pathway inhibition remain to be determined. Studies comparing transient and sustained ERK activation in other cellular contexts further support the relevance of signal duration to differentiation and transcriptional responses (11, 12). The recovery observed after delayed MEK inhibition further suggests that affected cardiomyocytes retain the capacity to re-establish key structural and transcriptional features of their contractile phenotype. The loss of H3K27ac at cardiac regulatory regions observed in BRAF^V600E^-expressing cells provides a basis for exploring how aberrant signaling affects the transcriptional mechanisms supporting this phenotype.

MEF2 family transcription factors play important roles in maintaining cardiac gene expression (13, 14). Their transcriptional output also depends on chromatin-associated cofactors (15, 16). The enrichment of MEF2 motifs in regions showing reduced H3K27ac is consistent with the suppression of sarcomere-associated genes observed in BRAF^V600E^-expressing cardiomyocytes. Changes in MEF2 activity or its associated chromatin regulators could contribute to this response, but this possibility remains to be tested.

Regions gaining H3K27ac were enriched for AP-1 motifs. AP-1 is a broadly used output of growth factor and MAPK signaling: constitutively active MEK enhances c-Fos and AP-1 reporter activity in cardiomyocytes (17), while growth factor-induced FOS/JUN participates in enhancer selection with the BAF complex in fibroblasts (18). Aberrant RAS–ERK signaling can also remodel enhancer-associated H3K27ac in noncardiac cells (19). The AP-1 motif-enriched regions observed here may therefore reflect a signaling-responsive chromatin response to BRAF^V600E^. Genes assigned to these regions were enriched for mesenchymal development and transforming growth factor beta response terms, suggesting candidate functions related to cellular remodeling. A similar association of H3K27ac loss with MEF2 motifs and H3K27ac gain with AP-1 motifs has been reported in mouse post-infarction border-zone cardiomyocytes (20). Our findings identify a comparable pattern following BRAF^V600E^ expression in neonatal rat cardiomyocytes.

Maintenance of the contractile gene program is essential for preserving the specialized function of cardiomyocytes. Its suppression by aberrant BRAF–MEK–ERK activation therefore represents a potential link between dysregulated signaling and impaired cardiac function. This possibility is relevant to RASopathies, in which pathogenic variants affecting the RAS–MAPK pathway can cause cardiomyopathy (21). MEK inhibition ameliorates cardiomyopathy in a RAF1-mutant mouse model of Noonan syndrome, and clinical improvement has also been reported in patients with the syndrome (22, 23). Our findings provide a cellular perspective on these observations by suggesting that aberrant MEK–ERK activity can compromise the transcriptional program supporting the contractile apparatus. The recovery of this program following delayed MEK inhibition raises the possibility that restoration of cardiomyocyte contractile gene expression contributes to the cardiac response to pathway inhibition.

Several limitations should be considered when interpreting these findings. Our experiments used neonatal rat cardiomyocyte monolayers expressing oncogenic BRAF^V600E^, and the extent to which these responses occur in mature myocardium or with germline RASopathy-associated variants remains to be established. Our analyses identify associations between H3K27ac changes and the suppression of the contractile gene program, while the contribution of individual regulatory regions and their associated factors requires functional investigation. Although regions losing H3K27ac were enriched for MEF2 motifs and a subset overlapped published cardiac MEF2 binding sites, whether BRAF^V600E^ alters MEF2 occupancy or transcriptional activity at these regions remains unresolved. Finally, recovery following delayed MEK inhibition was demonstrated at the structural and transcriptional levels; whether the accompanying H3K27ac changes also recover remains an open question.

Together, our findings show that oncogenic BRAF–MEK–ERK signaling disrupts sarcomere organization and suppresses the cardiomyocyte contractile gene program, accompanied by H3K27ac loss at MEF2 motif-enriched regions and gain at AP-1 motif-enriched regions. Delayed MEK inhibition promotes recovery of sarcomere organization and contractile gene expression.

## EXPERIMENTAL PROCEDURES

### Reagents and antibodies

Chemical inhibitors used in this study were trametinib and SCH772984 (Selleck Chemicals, #S2673 and #S7101, respectively). Trametinib and SCH772984 were used at 100 nM. Vehicle controls contained 0.1% DMSO. Primary antibodies used were anti-BRAF (Cell Signaling Technology, #14814), anti-ERK1/2 (Cell Signaling Technology, #4695), anti-phospho-ERK1/2 (Cell Signaling Technology, #4377), anti-GAPDH (Millipore, #MAB374), anti-cardiac troponin I (Abcam, #ab47003), and anti-H3K27ac (Cell Signaling Technology, #8173). HRP-conjugated anti-mouse and anti-rabbit IgG antibodies (MP Biomedical, #0855550 and #0855676, respectively) were used for immunoblotting. An Alexa Fluor 647-conjugated anti-rabbit IgG antibody (Thermo Fisher Scientific, #A21245) was used for immunofluorescence.

### Cell culture and isolation of neonatal rat cardiomyocytes

HEK293T cells were obtained from the American Type Culture Collection (CRL-11268) and maintained in high-glucose DMEM (Nacalai Tesque, #08459) supplemented with 10% fetal bovine serum (Sigma-Aldrich, #173012) and 1% penicillin–streptomycin (Fujifilm Wako, #168-23191) at 37°C in 5% CO₂. The cells tested negative for mycoplasma using MycoStrip (InvivoGen, #rep-mys).

Neonatal rat cardiomyocytes were isolated from postnatal day 0 Wistar rats as previously described (24). Excised hearts were incubated overnight at 4°C in 0.25% trypsin–EDTA (GIBCO), followed by digestion with collagenase type II (Worthington, CLS2, #LS004176). Cardiomyocytes were enriched by differential plating for 70 min at 37°C and seeded on type I collagen-coated tissue culture plates or glass-bottom dishes. Unless otherwise indicated, cells were cultured in DMEM containing 10% fetal bovine serum and 1% penicillin–streptomycin and used for experiments beginning the day after isolation. These experiments were approved by the Animal Care and Use Committee of the University of Osaka Graduate School of Medicine.

### Plasmid construction and virus production

The FLAG-tagged human BRAF^V600E^ coding sequence was cloned from pBABEbleo-Flag-BRAF^V600E^ (Addgene, #53156) into the pCDH-CMV/MCS-EF1-puro vector. The BRAF^SSDD^ (S465D/S467D) mutant was generated by site-directed mutagenesis, introducing S465D and S467D while reverting E600 to the wild-type valine. The resulting constructs were confirmed by Sanger sequencing. Third-generation lentivirus was produced using HEK293T cells as described previously (24). For the generation of adenovirus expressing LifeAct-TagGFP, we cloned the LifeAct-TagGFP coding sequence (derived from pCMV-LifeAct-GFP2 (NovoPro Biosciences)) into the pENTR1A Dual Selection vector (Invitrogen). Adenovirus production was performed using the ViraPower™ adenovirus expression system (Invitrogen) according to the manufacturer’s instructions.

### Lentivirus transduction

Cardiomyocytes were transduced with lentivirus at a multiplicity of infection (MOI) of 2 in DMEM supplemented with 8 μg/mL hexadimethrine bromide (Sigma-Aldrich, #H9268) at 24 h after plating. The medium was replaced 24 h later with DMEM containing 2 μg/mL puromycin, and cells were selected for 2 or 5 days, depending on the experiment.

### Immunoblotting

Cardiomyocytes were washed twice with cold PBS and lysed in modified Laemmli sample buffer lacking bromophenol blue and 2-mercaptoethanol. Lysates were boiled at 95°C for 5 min and sonicated. Protein concentration was measured using the Pierce BCA Protein Assay Kit (Thermo Fisher Scientific, #23225). Proteins were separated by SDS–PAGE and transferred to 0.45-μm PVDF membranes (Immobilon-P, Millipore, #IPVH00010) using a semidry transfer system. Membranes were blocked in 3% nonfat milk in TBS containing 0.1% Tween 20 for 30 min at room temperature. Primary antibodies were applied overnight at 4°C: anti-GAPDH (1:5,000), anti-ERK1/2 (1:4,000), anti-phospho-ERK1/2 (1:3,000), and anti-BRAF (1:2,000). The ERK1/2 and BRAF antibodies were diluted in Can Get Signal Immunoreaction Enhancer Solution 1 (TOYOBO, #NKB-101). After washing, membranes were incubated for 40 min at room temperature with HRP-conjugated secondary antibodies (1:8,000). Immunoreactive signals were detected using Chemi-Lumi One L (Nacalai Tesque, #07880-70) or Chemi-Lumi One Super (Nacalai Tesque, #02230-30) and imaged using an ImageQuant LAS 4000 system.

### Immunofluorescence

Cardiomyocytes were seeded at 2.5 × 10⁶ cells per type I collagen-coated 35-mm glass-bottom dish. After the indicated treatments, cells were washed twice with PBS and fixed in 4% paraformaldehyde for 15 min at room temperature. They were washed three times with PBS, permeabilized with 0.2% Triton X-100 in PBS for 5 min, and blocked with 3% globulin-free bovine serum albumin in PBS for 30 min at room temperature.

Cells were incubated overnight at 4°C with anti-cardiac troponin I (1:1,000) in blocking solution. After washing, they were incubated with Alexa Fluor 647-conjugated anti-rabbit IgG (1:500) for 1 h at room temperature. Nuclei were stained with Hoechst 33342 for 30 min. Images were acquired using an FV3000 confocal microscope (Olympus).

### Time-lapse imaging

Cardiomyocytes were simultaneously transduced with a lentivirus encoding BRAF^V600E^ or BRAF^SSDD^ and an adenovirus expressing LifeAct-TagGFP. Vehicle or trametinib (100 nM) was added at 24 or 72 h after BRAF^V600E^ transduction. Fluorescence and phase-contrast images were acquired at 20-min, 30-min, or 1-h intervals using an LCV110 incubator-integrated microscope (Olympus) under standard cell culture conditions. Images were processed using MetaMorph. For Supplementary Movie S1, images acquired over 48 h at 20-min intervals for vehicle-treated cells and 30-min intervals for trametinib-treated cells were cropped to identical dimensions (480 × 400 pixels). To facilitate visualization of actin filament organization despite temporal variations in fluorescence intensity, each frame was linearly rescaled to an 8-bit intensity range using the 1st and 99.8th percentiles of pixel intensities as the lower and upper display limits, respectively. The display limits were temporally smoothed using a Gaussian filter (σ = 1 h) to reduce flickering. No temporal smoothing of the image data itself was performed. The two image sequences were synchronized according to elapsed time by retaining the most recently acquired frame until the next acquisition time point, without temporal interpolation. Full-field images shown in Fig. 1C were processed using the same intensity-adjustment procedure. For Supplementary Movie S2, full-field images (696 × 520 pixels) acquired at 1-h intervals over 96 h were linearly rescaled to an 8-bit intensity range using identical, fixed display limits for both treatment groups and all time points. No gamma correction was applied to either movie. Both movies were assembled using Python and encoded in MP4 format (H.264) using FFmpeg. The display-adjusted images were used for visualization only and not for quantitative analysis of fluorescence intensity. ChatGPT (OpenAI) was used to assist with the preparation and revision of scripts for data analysis, visualization, image intensity adjustment, and movie assembly. The authors reviewed the scripts and checked the outputs.

### RNA sequencing and analysis

Total RNA was extracted from cardiomyocytes using Sepasol-RNA I Super G (Nacalai Tesque, #09379-55). Cells were washed twice with cold PBS before lysis, and RNA was isolated by chloroform extraction and isopropanol precipitation according to the manufacturer’s protocol. RNA concentration and purity were assessed by absorbance at 260 nm, and samples were stored at −80°C.

Ribosomal RNA was depleted using the QIAseq FastSelect rRNA HMR Kit (QIAGEN, #334385). Sequencing libraries were prepared using the QIAseq Stranded RNA Library Kit UDI (QIAGEN, #180450) and converted using the MGIEasy Universal Library Conversion Kit (MGI, #1000004155). Libraries were sequenced on a DNBSEQ-G400 platform (MGI).

Adapter and quality trimming was performed using Trim Galore! (v0.6.7), Trimmomatic (v0.39), and Cutadapt (v3.7), and read quality was assessed using FastQC (v0.11.9). Reads were aligned to the rat reference genome rn6 using STAR (v2.7.10a). Gene expression was quantified using RSEM (v1.3.1) and featureCounts (v2.0.1). RSEM-derived gene counts were analyzed using DESeq2 with experimental condition as the design factor and two biological replicates per group. Comparisons were performed between BRAF^V600E^- and BRAF^SSDD^-expressing cardiomyocytes and between delayed trametinib and delayed vehicle treatment in BRAF^V600E^-expressing cardiomyocytes. Genes with an adjusted P value < 0.05 were considered differentially expressed, without an additional fold-change cutoff. For KEGG enrichment analysis, genes were selected using log₂ fold change < −1.5 for the former comparison and > 1.5 for the latter, without additional filtering by adjusted P value. Genes with missing log₂ fold-change values were excluded. Ensembl gene IDs were converted to Entrez Gene IDs using the bitr function and org.Rn.eg.db. Enrichment analysis was performed using enrichKEGG() in clusterProfiler (v4.8.1), with organism = “rno” and no custom background gene set. The ten pathways with the smallest unadjusted P values were plotted.

RNA-seq data are available from the Gene Expression Omnibus under accession number GSE358746.

### Quantitative reverse transcription PCR

Total RNA was extracted as described above and reverse-transcribed using the High-Capacity cDNA Reverse Transcription Kit (Applied Biosystems, #4368814) according to the manufacturer’s instructions. The following primer pairs were used for quantitative real-time PCR (forward and reverse, respectively): *Rn18s*, 5’-GGTGCATGGCCGTTCTTA-3’ and 5’-TCGTTCGTTATCGGAATTAACC-3’; *Myl2*, 5’-CTCCAACGTGTTCTCCATGTT-3’ and 5’-TGTTCTGGTCCATGATTGTGA-3’; *Actc1*, 5’-CAACTGACCCCGTCCATCAG-3’ and 5’-CTGTGGGATCTGTAGGCGTG-3’; *Tnni3*, 5’-AAGCAGGTGAAGAAGGAGGAC-3’ and 5’-CGATATTCTTGCGCCAGTC-3’; *Tpm1*, 5’-TCATTGAAAGCCGAGCCCAA-3’ and 5’-CTTACGGGCCACCTCTTCAT-3’; *Actb*, 5’-CCCGCGAGTACAACCTTCT-3’ and 5’-CGTCATCCATGGCGAACT-3’.

qPCR reactions were performed by using Brilliant III Ultra – Fast SYBR Green QPCR Master Mix (Agilent) on Step One Plus (Applied Biosystems). The thermal cycling conditions were 95°C for 20 s, followed by 40 cycles of 95°C for 1 s and 60°C for 20 s. Melt-curve analysis was performed at 95°C for 1 s and 60°C for 20 s, followed by an increase to 95°C at 0.1°C/s and a final hold at 95°C for 1 s. The heated lid was set to 105°C. The experiments were performed independently three times, with four culture dishes per condition in each experiment. Data from one representative experiment are shown. Ct values for *Actc1*, *Myl2*, *Tnni3*, and *Tpm1* were normalized to *Rn18s* to obtain ΔCt values. Relative expression was calculated using the 2^−ΔΔCt^ method, with the indicated control group as the calibrator.

### CUT&Tag and analysis

H3K27ac CUT&Tag was performed on cardiomyocytes harvested 72 h after transduction using the CUT&Tag-IT Assay Kit, Anti-Rabbit (Active Motif, #53160), with two biological replicates per group. Harvested cells were washed twice with 1× wash buffer by centrifugation at 1,000 × g for 3 min and incubated with concanavalin A magnetic beads (Cell Signaling Technology, #93569S) for 10 min at room temperature. Bead-bound cells were incubated overnight at 4°C with 1 μL (31 ng) of anti-H3K27ac antibody per sample in antibody buffer, followed by guinea pig anti-rabbit secondary antibody (1:100) for 1 h at room temperature. Samples were incubated with purified pA–Tn5 transposomes for 1 h at room temperature, followed by tagmentation at 37°C for 60 min.

Tagmented DNA was amplified for 14 PCR cycles using Q5 High-Fidelity DNA Polymerase (New England Biolabs, #M0491L), and libraries were purified with AMPure XP beads (Beckman Coulter, #A63880). Purified libraries were stored at −20°C before sequencing on an Illumina NovaSeq 6000. Paired-end reads were processed using fastp and aligned to the rat reference genome rn6 using Bowtie2 (v2.3.5.1) with the options --no-mixed --no-discordant -X 2000. Unmapped reads and alignments with mapping quality scores below 42 were excluded using SAMtools. BigWig files were generated using deepTools bamCoverage with counts-per-million (CPM) normalization. Peaks were called using MACS2.

For replicate correlation analysis, the rn6 nuclear genome was divided into nonoverlapping 5-kb bins. Properly paired, primary, nonduplicate fragments with mapping quality ≥42 were counted once per fragment in each bin they overlapped. Counts were normalized to counts per million retained fragments (CPM), including mitochondrial fragments in the normalization denominator. Mitochondrial bins and bins with zero counts in all four samples were excluded, leaving 479,028 bins. Pairwise Pearson correlation coefficients were calculated from log₂(CPM + 1)-transformed counts and displayed as a heatmap. No filtering based on differential H3K27ac signal was applied.

For the heat maps and average signal profiles in Fig. 3B and C, a common set of genomic intervals was generated by merging MACS2 peak intervals across the four samples. For each interval, the mean of overlapping MACS2 treatment-pileup bedGraph values was calculated using bedtools map and then averaged across the two samples in each group. Regions were classified as showing signal loss when the mean BRAF^V600E^ value was ≤0.5 times the BRAF^SSDD^ value, signal gain when it was ≥1.5 times the BRAF^SSDD^ value, and unchanged signal otherwise. This classification was based on signal values rather than statistical significance. For visualization, each peak region was scaled to 6 kb with 3-kb upstream and downstream flanking regions using deepTools computeMatrix in scale-regions mode with a bin size of 10 bp. Heat maps and average profiles were generated from CPM-normalized bigWig signals.

For the differential analysis shown in Fig. 3D, reads were counted using DiffBind with summits = 250, yielding 501-bp intervals centered on consensus summits. Differential H3K27ac signals were assessed using DESeq2. Regions with FDR < 0.05 and |log₂ fold change| > 1 were highlighted as increased or decreased according to the sign of the fold change. Fold changes were defined as BRAF^V600E^ relative to BRAF^SSDD^.

Regions used for motif enrichment analysis in Fig. 3E and F were selected in a separate analysis. Peaks from the four samples were merged into a nonredundant set of genomic intervals, reads were counted using featureCounts, and differential signals were assessed using DESeq2. Regions with an adjusted P-value < 0.05 were separated into decreased and increased groups according to the sign of the log_2_ fold change, without an additional fold-change cutoff. These sets comprised 1,286 decreased and 1,379 increased regions.

CUT&Tag data are available from the Gene Expression Omnibus under accession number GSE358879.

### Motif, binding-site overlap, and functional enrichment analyses

Known-motif enrichment in the separately selected decreased and increased regions described above was assessed using HOMER findMotifsGenome.pl with the rat reference genome rn6 and the options “-size 200 -mask.” The top five enriched known motifs in each group are shown in Fig. 3E and F.

The signal-loss and signal-gain regions defined for Fig. 3B and C were used for functional annotation. To identify candidate MEF2-associated regions, rat H3K27ac-loss regions were converted from rn6 to mm10 coordinates using UCSC liftOver and intersected with published mouse ventricular cardiomyocyte MEF2A and MEF2C ChIP-seq peaks from GSE215019. These bioChIP-seq datasets were generated from neonatal mouse ventricles using mice expressing endogenously FLAG- and biotin-tagged MEF2A or MEF2C. Only ventricular samples V1 and V2 were used.

Sequences corresponding to H3K27ac-gain regions were extracted from rn6 without flanking extension and scanned using FIMO v5.5.6 with 20 AP-1-related motif matrices from JASPAR. Both strands were searched using a P-value threshold of 1 × 10⁻⁴, without filtering by q value.

Genes were assigned by proximity to rn6 RefSeq transcript annotations. For the AP-1 analysis, gene assignment was based on motif-occurrence coordinates. Duplicate gene symbols were removed before downstream analysis. Gene Ontology enrichment analysis was performed using clusterProfiler and org.Rn.eg.db. Gene symbols were converted to Entrez Gene IDs, and enrichGO() was run with ont = “ALL”, pAdjustMethod = “BH”, pvalueCutoff = 0.05, and qvalueCutoff = 0.2. No custom background gene set was specified.

### Statistical analysis

Immunoblotting, immunofluorescence, time-lapse imaging, and quantitative RT-PCR experiments were independently repeated three times. Quantitative RT-PCR data are presented as mean ± SD of four culture dishes per condition from one representative experiment. Statistical significance was assessed using one-way ANOVA followed by Tukey’s multiple-comparison test. *P < 0.05, **P < 0.01, ***P < 0.001, and ****P < 0.0001; ns, not significant. RNA-seq and CUT&Tag analyses used two biological replicates per group. Statistical procedures for sequencing and functional enrichment analyses are described in the corresponding Methods sections.

## DATA AVAILABILITY

RNA-seq and H3K27ac CUT&Tag data have been deposited in the Gene Expression Omnibus under SuperSeries accession number GSE358880, comprising GSE358746 (RNA-seq) and GSE358879 (H3K27ac CUT&Tag). Other data supporting the findings are included in the article and supporting information.

## ACKNOWLEDGEMENTS

We thank M. Kishimoto and E. Takata for technical assistance, Y. Okada and H. Kawasaki for secretarial work. This study was supported by the Center for Medical Research and Education, Graduate School of Medicine, The University of Osaka.

## AUTHOR CONTRIBUTIONS

**Kyoko Ueda:** Investigation, Methodology, Visualization, and Data curation. **Hijiri Inoue:** Methodology and Data curation. **Ruiwen Yang:** Methodology. **Chisato Okamoto:** Methodology and Conceptualization. **Hidetaka Kioka:** Methodology and Conceptualization. **Osamu Tsukamoto:** Conceptualization and Resources. **Ken Matsuoka:** Methodology and Data curation. **Seiji Takashima:** Supervision, Funding acquisition, and Writing – review & editing. **Hisakazu Kato:** Supervision, Project administration, Conceptualization, Writing - Original Draft, and Funding acquisition.

## DECLARATION OF GENERATIVE AI AND AI-ASSISTED TECHNOLOGIES IN THE WRITING PROCESS

During manuscript preparation, the authors used ChatGPT (OpenAI) to improve the language and clarity of the text. The authors reviewed and edited the output and take full responsibility for the content of the article.

## REFERENCES

1. Bergmann, O., Zdunek, S., Felker, A., Salehpour, M., Alkass, K., Bernard, S., Sjostrom, S. L., Szewczykowska, M., Jackowska, T., Dos Remedios, C., Malm, T., Andrä, M., Jashari, R., Nyengaard, J. R., Possnert, G., Jovinge, S., Druid, H., and Frisén, J. (2015) Dynamics of cell generation and turnover in the human heart. Cell. 161, 1566–1575

2. Rebsamen, M. C., Arrighi, J. F., Juge-Aubry, C. E., Vallotton, M. B., and Lang, U. (2000) Epidermal growth factor induces hypertrophic responses and Stat5 activation in rat ventricular cardiomyocytes. J. Mol. Cell. Cardiol. 32, 599–610

3. Li, F., Wang, X., Capasso, J. M., and Gerdes, A. M. (1996) Rapid transition of cardiac myocytes from hyperplasia to hypertrophy during postnatal development. J. Mol. Cell. Cardiol. 28, 1737–1746

4. D’Uva, G., Aharonov, A., Lauriola, M., Kain, D., Yahalom-Ronen, Y., Carvalho, S., Weisinger, K., Bassat, E., Rajchman, D., Yifa, O., Lysenko, M., Konfino, T., Hegesh, J., Brenner, O., Neeman, M., Yarden, Y., Leor, J., Sarig, R., Harvey, R. P., and Tzahor, E. (2015) ERBB2 triggers mammalian heart regeneration by promoting cardiomyocyte dedifferentiation and proliferation. Nat. Cell Biol. 17, 627–638

5. Davies, H., Bignell, G. R., Cox, C., Stephens, P., Edkins, S., Clegg, S., Teague, J., Woffendin, H., Garnett, M. J., Bottomley, W., Davis, N., Dicks, E., Ewing, R., Floyd, Y., Gray, K., Hall, S., Hawes, R., Hughes, J., Kosmidou, V., Menzies, A., Mould, C., Parker, A., Stevens, C., Watt, S., Hooper, S., Wilson, R., Jayatilake, H., Gusterson, B. A., Cooper, C., Shipley, J., Hargrave, D., Pritchard-Jones, K., Maitland, N., Chenevix-Trench, G., Riggins, G. J., Bigner, D. D., Palmieri, G., Cossu, A., Flanagan, A., Nicholson, A., Ho, J. W. C., Leung, S. Y., Yuen, S. T., Weber, B. L., Seigler, H. F., Darrow, T. L., Paterson, H., Marais, R., Marshall, C. J., Wooster, R., Stratton, M. R., and Futreal, P. A. (2002) Mutations of the BRAF gene in human cancer. Nature. 417, 949–954

6. Clerk, A., Meijles, D. N., Hardyman, M. A., Fuller, S. J., Chothani, S. P., Cull, J. J., Cooper, S. T. E., Alharbi, H. O., Vanezis, K., Felkin, L. E., Markou, T., Leonard, S. J., Shaw, S. W., Rackham, O. J. L., Cook, S. A., Glennon, P. E., Sheppard, M. N., Sembrat, J. C., Rojas, M., McTiernan, C. F., Barton, P. J., and Sugden, P. H. (2022) Cardiomyocyte BRAF and type 1 RAF inhibitors promote cardiomyocyte and cardiac hypertrophy in mice in vivo. Biochem. J. 479, 401–424

7. Strash, N., DeLuca, S., Janer Carattini, G. L., Chen, Y., Wu, T., Helfer, A., Scherba, J., Wang, I., Jain, M., Naseri, R., and Bursac, N. (2024) Time-dependent effects of BRAF-V600E on cell cycling, metabolism, and function in engineered myocardium. Sci Adv. 10, eadh2598

8. Cope, N., Novak, B., Candelora, C., Wong, K., Cavallo, M., Gunderwala, A., Liu, Z., Li, Y., and Wang, Z. (2019) Biochemical characterization of full-length oncogenic BRAFV600E together with molecular dynamics simulations provide insight into the activation and inhibition mechanisms of RAF kinases. Chembiochem. 20, 2850–2861

9. Riedl, J., Crevenna, A. H., Kessenbrock, K., Yu, J. H., Neukirchen, D., Bista, M., Bradke, F., Jenne, D., Holak, T. A., Werb, Z., Sixt, M., and Wedlich-Soldner, R. (2008) Lifeact: a versatile marker to visualize F-actin. Nat. Methods. 5, 605–607

10. Cao, Y., Zhang, X., Akerberg, B. N., Yuan, H., Sakamoto, T., Xiao, F., VanDusen, N. J., Zhou, P., Sweat, M. E., Wang, Y., Prondzynski, M., Chen, J., Zhang, Y., Wang, P., Kelly, D. P., and Pu, W. T. (2023) In Vivo Dissection of Chamber-Selective Enhancers Reveals Estrogen-Related Receptor as a Regulator of Ventricular Cardiomyocyte Identity. Circulation. 147, 881–896

11. Traverse, S., Gomez, N., Paterson, H., Marshall, C., and Cohen, P. (1992) Sustained activation of the mitogen-activated protein (MAP) kinase cascade may be required for differentiation of PC12 cells. Comparison of the effects of nerve growth factor and epidermal growth factor. Biochem. J. 288 (Pt 2), 351–355

12. Murphy, L. O., Smith, S., Chen, R.-H., Fingar, D. C., and Blenis, J. (2002) Molecular interpretation of ERK signal duration by immediate early gene products. Nat. Cell Biol. 4, 556–564

13. Desjardins, C. A., and Naya, F. J. (2016) The function of the MEF2 family of transcription factors in cardiac development, cardiogenomics, and direct reprogramming. J. Cardiovasc. Dev. Dis. 3, 26

14. Desjardins, C. A., and Naya, F. J. (2017) Antagonistic regulation of cell-cycle and differentiation gene programs in neonatal cardiomyocytes by homologous MEF2 transcription factors. J. Biol. Chem. 292, 10613–10629

15. Lu, J., McKinsey, T. A., Nicol, R. L., and Olson, E. N. (2000) Signal-dependent activation of the MEF2 transcription factor by dissociation from histone deacetylases. Proc. Natl. Acad. Sci. U. S. A. 97, 4070–4075

16. Kojima, H., Sadahiro, T., Muraoka, N., Yamakawa, H., Hashimoto, H., Ishii, R., Gosho, M., Abe, Y., Yamada, Y., Nakano, K., Honda, S., Fujita, R., Akiyama, T., Sunagawa, Y., Morimoto, T., Tsukahara, T., Hirai, H., Fukuda, K., and Ieda, M. (2023) MEF2C/p300-mediated epigenetic remodeling promotes the maturation of induced cardiomyocytes. Stem Cell Reports. 18, 1274–1283

17. Thorburn, J., Carlson, M., Mansour, S. J., Chien, K. R., Ahn, N. G., and Thorburn, A. (1995) Inhibition of a signaling pathway in cardiac muscle cells by active mitogen-activated protein kinase kinase. Mol. Biol. Cell. 6, 1479–1490

18. Vierbuchen, T., Ling, E., Cowley, C. J., Couch, C. H., Wang, X., Harmin, D. A., Roberts, C. W. M., and Greenberg, M. E. (2017) AP-1 Transcription Factors and the BAF Complex Mediate Signal-Dependent Enhancer Selection. Mol. Cell. 68, 1067–1082.e12

19. Nabet, B., Ó Broin, P., Reyes, J. M., Shieh, K., Lin, C. Y., Will, C. M., Popovic, R., Ezponda, T., Bradner, J. E., Golden, A. A., and Licht, J. D. (2015) Deregulation of the Ras-Erk signaling axis modulates the enhancer landscape. Cell Rep. 12, 1300–1313

20. Günthel, M., van Duijvenboden, K., de Bakker, D. E. M., Hooijkaas, I. B., Bakkers, J., Barnett, P., and Christoffels, V. M. (2021) Epigenetic state changes underlie metabolic switch in mouse post-infarction border zone cardiomyocytes. J. Cardiovasc. Dev. Dis. 8, 134

21. Delogu, A. B., Limongelli, G., Versacci, P., Adorisio, R., Kaski, J. P., Blandino, R., Maiolo, S., Monda, E., Putotto, C., De Rosa, G., Chatfield, K. C., Gelb, B. D., and Calcagni, G. (2022) The heart in RASopathies. Am. J. Med. Genet. C Semin. Med. Genet. 190, 440–451

22. Wu, X., Simpson, J., Hong, J. H., Kim, K.-H., Thavarajah, N. K., Backx, P. H., Neel, B. G., and Araki, T. (2011) MEK-ERK pathway modulation ameliorates disease phenotypes in a mouse model of Noonan syndrome associated with the Raf1(L613V) mutation. J. Clin. Invest. 121, 1009–1025

23. Andelfinger, G., Marquis, C., Raboisson, M.-J., Théoret, Y., Waldmüller, S., Wiegand, G., Gelb, B. D., Zenker, M., Delrue, M.-A., and Hofbeck, M. (2019) Hypertrophic cardiomyopathy in Noonan syndrome treated by MEK-inhibition. J. Am. Coll. Cardiol. 73, 2237–2239

24. Kamikubo, K., Kato, H., Kioka, H., Yamazaki, S., Tsukamoto, O., Nishida, Y., Asano, Y., Imamura, H., Kawahara, H., Shintani, Y., and Takashima, S. (2019) A molecular triage process mediated by RING finger protein 126 and BCL2-associated athanogene 6 regulates degradation of G0/G1 switch gene 2. J. Biol. Chem. 294, 14562–14573

