## Supporting Information for "BRAF^V600E^-driven ERK activation induces reversible sarcomere disruption and H3K27ac redistribution in neonatal cardiomyocytes"


This file contains the following contents:

1. Supplementary Figures and Legends
2. Supplementary Movie Legends

### Supplementary Figures and Legends

#### Figure S1

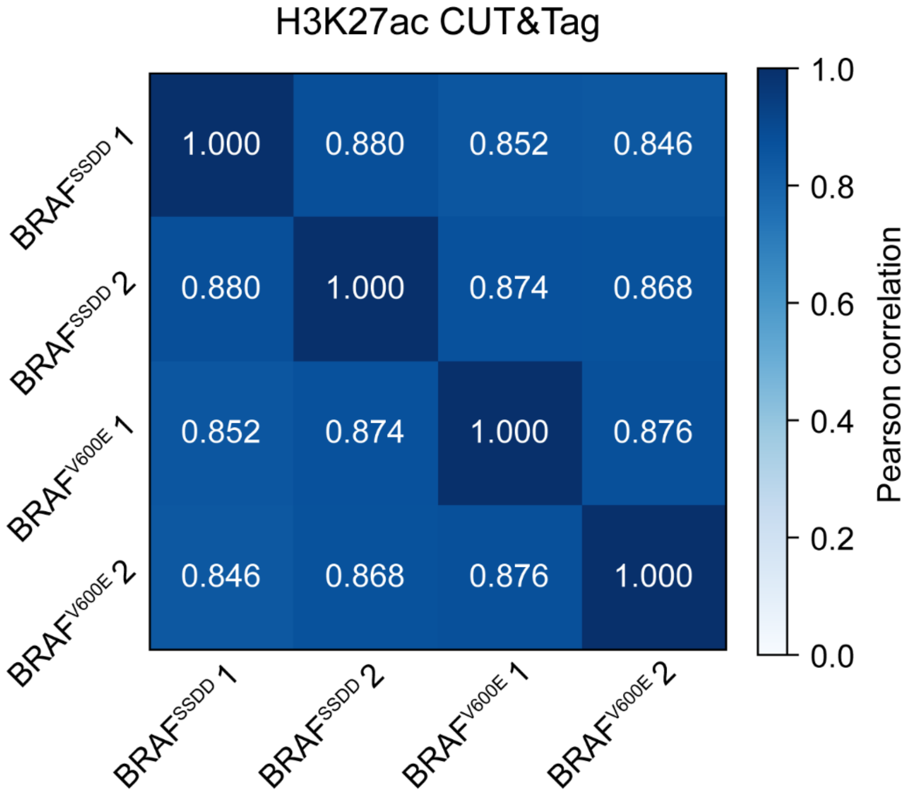


**Figure S1.** Correlation analysis of H3K27ac CUT&Tag biological replicates. Heatmap showing pairwise Pearson correlation coefficients between H3K27ac CUT&Tag profiles from neonatal rat ventricular cardiomyocytes expressing $BRAF^{SSDD}$ or $BRAF^{V600E}$. Correlations were calculated from $\log_2(CPM + 1)$-transformed fragment counts in nonoverlapping 5-kb bins across the rn6 nuclear genome. Bins with zero counts in all four samples were excluded. Numbers 1 and 2 denote independent biological replicates within each group.

### Figure S2

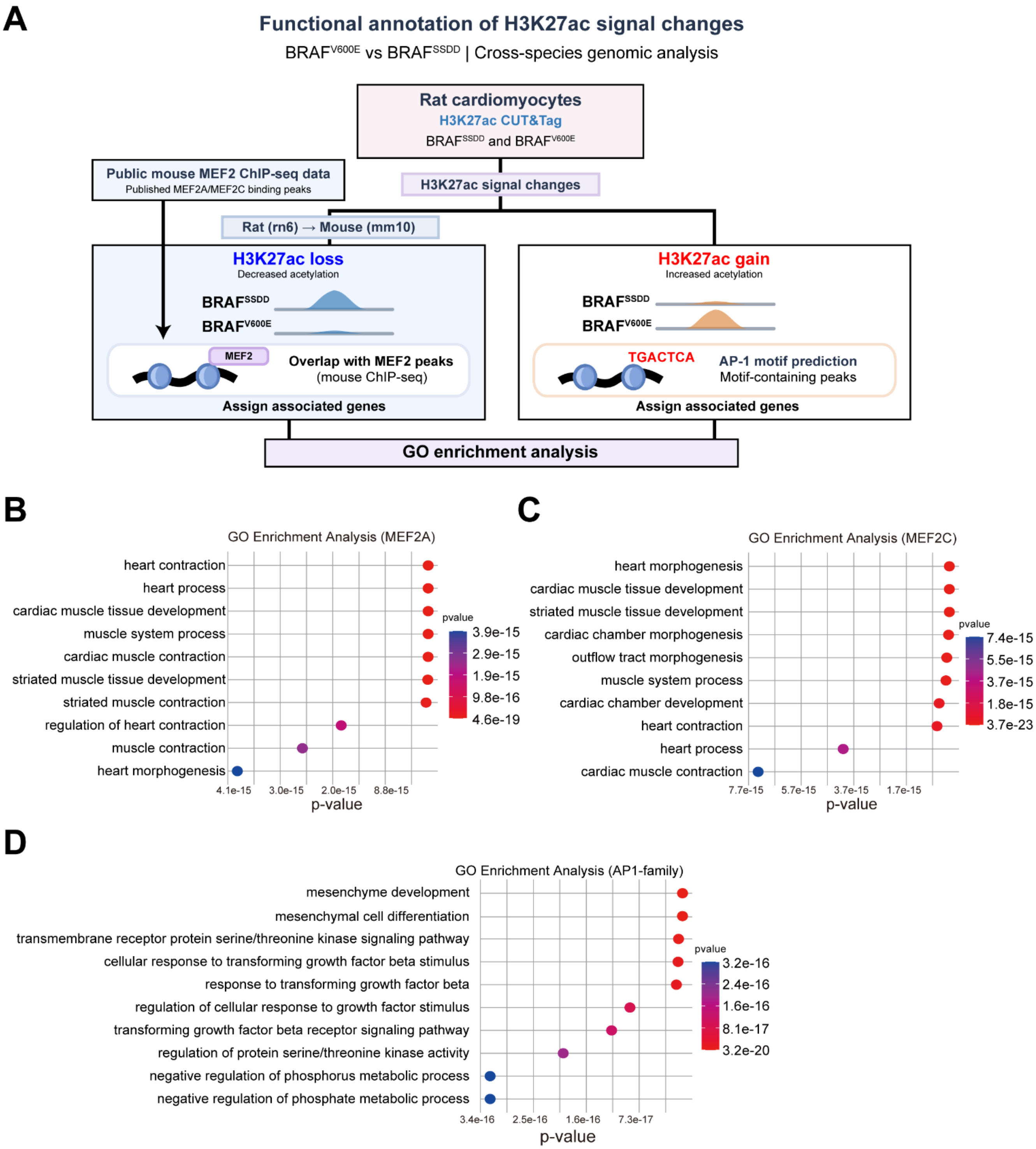

A
Functional annotation of H3K27ac signal changes
$BRAF^{V600E}$ vs $BRAF^{SSDD}$ | Cross-species genomic analysis
Rat cardiomyocytes
H3K27ac CUT&Tag
$BRAF^{SSDD}$ and $BRAF^{V600E}$
Public mouse MEF2 ChIP-seq data
Published MEF2A/MEF2C binding peaks
H3K27ac signal changes
Rat (rn6) → Mouse (mm10)
H3K27ac loss
Decreased acetylation
$BRAF^{SSDD}$
$BRAF^{V600E}$
MEF2
Overlap with MEF2 peaks
(mouse ChIP-seq)
Assign associated genes
H3K27ac gain
Increased acetylation
$BRAF^{SSDD}$
$BRAF^{V600E}$
TGACTCA
AP-1 motif prediction
Motif-containing peaks
Assign associated genes
GO enrichment analysis
B
GO Enrichment Analysis (MEF2A)
heart contraction
heart process
cardiac muscle tissue development
muscle system process
cardiac muscle contraction
striated muscle tissue development
striated muscle contraction
regulation of heart contraction
muscle contraction
heart morphogenesis
4.1e-15
3.0e-15
2.0e-15
8.8e-15
p-value
pvalue
3.9e-15
2.9e-15
1.9e-15
9.8e-16
4.6e-19
C
GO Enrichment Analysis (MEF2C)
heart morphogenesis
cardiac muscle tissue development
striated muscle tissue development
cardiac chamber morphogenesis
outflow tract morphogenesis
muscle system process
cardiac chamber development
heart contraction
heart process
cardiac muscle contraction
7.7e-15
5.7e-15
3.7e-15
1.7e-15
p-value
pvalue
7.4e-15
5.5e-15
3.7e-15
1.8e-15
3.7e-23
D
GO Enrichment Analysis (AP1-family)
mesenchyme development
mesenchymal cell differentiation
transmembrane receptor protein serine/threonine kinase signaling pathway
cellular response to transforming growth factor beta stimulus
response to transforming growth factor beta
regulation of cellular response to growth factor stimulus
transforming growth factor beta receptor signaling pathway
regulation of protein serine/threonine kinase activity
negative regulation of phosphorus metabolic process
negative regulation of phosphate metabolic process
3.4e-16
2.5e-16
1.6e-16
7.3e-17
p-value
pvalue
3.2e-16
2.4e-16
1.6e-16
8.1e-17
3.2e-20

**Figure S2.** MEF2- and AP-1-associated regions have distinct functional annotations. (A) Analysis workflow for H3K27ac regions showing decreased or increased signal in $BRAF^{V600E}$-expressing cardiomyocytes relative to $BRAF^{SSDD}$-expressing cells. (B, C) GO enrichment analysis of genes associated with H3K27ac-loss regions overlapping published mouse ventricular cardiomyocyte MEF2A (B) or MEF2C (C) ChIP-seq peaks following conversion of rat regions to mouse genomic coordinates. (D) GO enrichment analysis of genes assigned to predicted AP-1 motif occurrences within H3K27ac-gain regions. The horizontal axes and point colors indicate unadjusted enrichment P values.

### Supplementary Movie Legends

**Supplementary Movie S1.** Time-lapse imaging of actin cytoskeletal remodeling in $BRAF^{V600E}$-expressing cardiomyocytes. Representative time-lapse images of cardiomyocytes co-expressing $BRAF^{V600E}$ and LifeAct-TagGFP. Vehicle (left) or trametinib (right) was added 24 h after viral transduction, and imaging was performed over 48 h. Playback was synchronized according to elapsed time without temporal interpolation. Yellow arrowheads intermittently indicate cells of interest. The movie is played at 7,200 times the actual speed. Scale bars, 20 µm.

**Supplementary Movie S2.** Time-lapse imaging of actin cytoskeletal remodeling following delayed trametinib treatment. Representative time-lapse images of cardiomyocytes co-expressing $BRAF^{V600E}$ and LifeAct-TagGFP. Vehicle (left) or trametinib (right) was added 72 h after viral transduction, and imaging was performed over the following 96 h. The movie is played at 14,400 times the actual speed. Scale bars, 20 µm.
